# Biological sex and brain region influence the pharmacology of metabotropic glutamate receptor 5 negative allosteric modulators

**DOI:** 10.64898/2026.12.01.770642

**Authors:** Jackson A. Kos, Monica Langiu, Shane D. Hellyer, Karen J. Gregory

## Abstract

Metabotropic glutamate receptor 5 (mGlu_5_) negative allosteric modulators (NAMs) are emerging therapeutics for various neurodegenerative and psychiatric disorders. While several chemically diverse mGlu_5_ NAMs have entered the developmental pipeline, none have progressed beyond phase II clinical trials due to translational issues, including poor efficacy. Biological sex is known to impact mGlu_5_ NAM efficacy in various rodent disease models, and modifies protein-protein and protein-lipid interactions underlying receptor function. However, whether biological sex influences mGlu_5_ NAM molecular pharmacology remains unknown. Here, we implemented a visual workflow to accurately assign sex of late-term gestational mice, and established sex-differentiated brain cultures amenable to medium throughput experimentation. Using Ca^2+^ mobilisation assays, we screened twelve structurally and functionally distinct mGlu_5_ NAMs in cortical cultures. A smaller subset of six prototypical and clinically relevant NAMs were further evaluated in hippocampal cultures. The mGlu_5_ surrogate agonist, quisqualate, evoked a comparable response in all culture types. Strikingly, pharmacology differed between sex and brain region for select allosteric ligands, most notably basimglurant, with higher affinity in male versus female hippocampal cultures, and hippocampal versus cortical cultures. Oestrogen receptor activation modulated the quisqualate maximal effect, albeit with equivalent effects between sexes, suggesting functional cross-talk between oestrogen receptors does not influence mGlu_5_ pharmacology. Overall, this study establishes a useful *in vitro* model to probe sex differences in receptor pharmacology, which may better inform rational drug discovery of precision medicines for both men and women.

**Highlights:**

- Adapted sex-differentiated mouse brain cultures for pharmacological testing
- Sex-differentiated brain cultures were amenable to medium throughput screening
- Identified sex differences in mGlu_5_ negative allosteric modulation
- Potential implications for translational drug discovery

**Graphical abstract:** 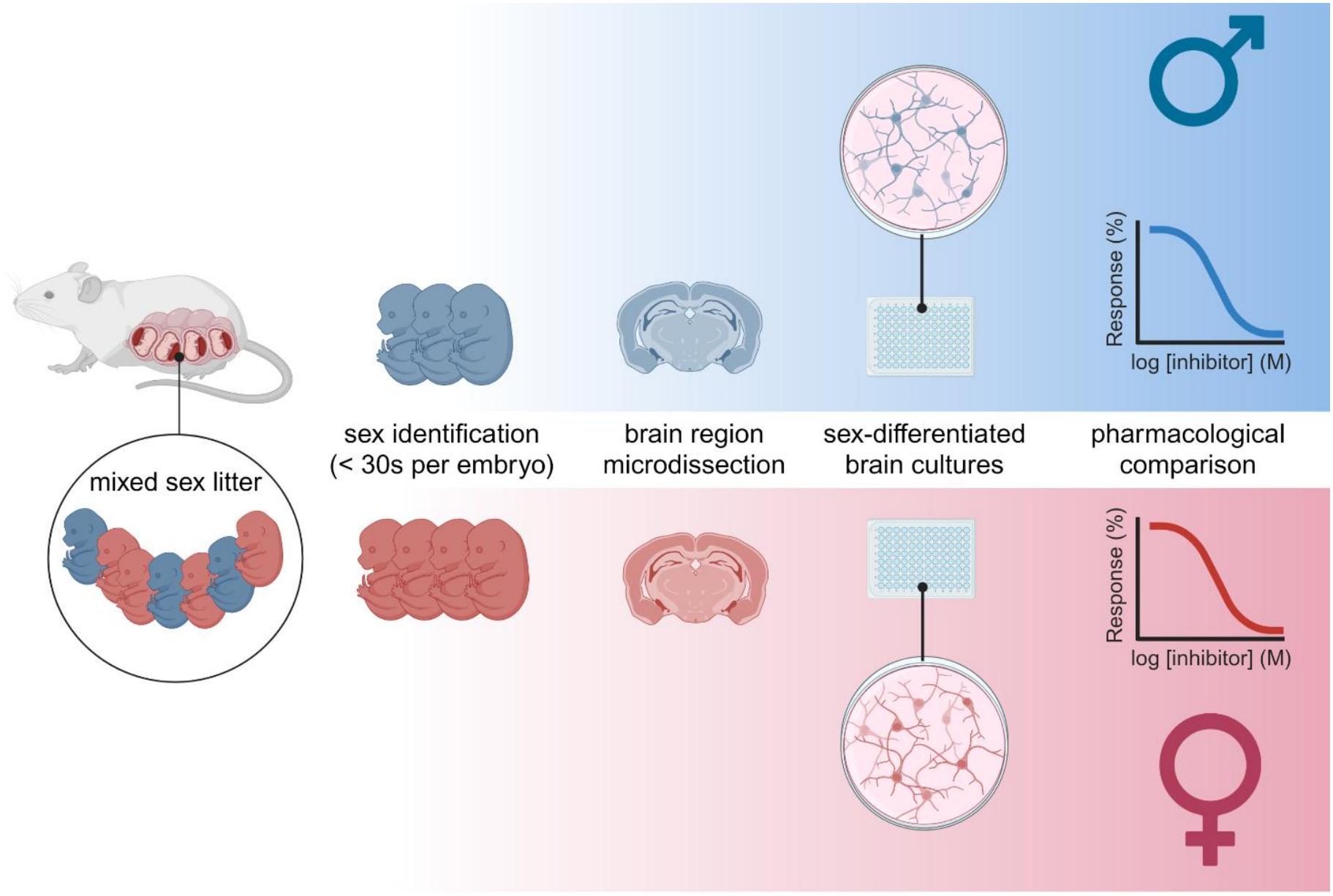

## 1. Introduction

Glutamate, the predominant excitatory neurotransmitter in the mammalian CNS, plays a vital role in coordinating neurotransmission and fine-tuning synaptic plasticity mediated through ionotropic and metabotropic glutamate receptors. Metabotropic glutamate receptor 5 (mGlu_5_) is a Class C G protein-coupled receptor abundantly expressed in brain regions associated with cognition, memory, reward and emotion, highlighting its critical function in modulating higher order processes and behaviour^1^. Glutamatergic dysfunction is evident across diverse CNS conditions, whereby pathophysiological changes are related to mGlu_5_ overexpression and/or hyperfunction, and ameliorated by genetically or pharmacologically silencing mGlu_5_^2^. Consequently, mGlu_5_ inhibition is an emerging therapeutic strategy for various neurodegenerative, neurodevelopmental and psychiatric disorders^2^. Developing selective mGlu_5_ inhibitors has largely relied on targeting topographically distinct allosteric sites within the 7-transmembrane domain, as the glutamate binding site located within the large extracellular N-terminus is highly conserved^3^. These ligands, known as negative allosteric modulators (NAM), fine-tune the affinity and/or efficacy of glutamate through a property known as cooperativity, while preserving the spatiotemporal fidelity of glutamatergic tone. Despite robust preclinical validation, translation of mGlu_5_ NAMs has been hindered by metabolism-related toxicity, adverse effects and/or limited efficacy^4^. More refined drug discovery approaches are required to better predict drug effects in humans.

Drug candidates are typically optimised using recombinant cell lines, which are a cost-effective screening system, but do not recapitulate the complex physiology of the brain ^5^. Physiologically-relevant processes including neurotransmitter reuptake/production and specific protein-protein interactions could influence receptor function in native cells (e.g. neurons), but not recombinant cells^6^. Additionally, the brain contains diverse neuronal and glial populations working in tandem to regulate biological functions, which are not recapitulated in simple recombinant systems^7^. Importantly, select mGlu_5_ NAMs display distinct potency in rat neonatal cultures from different brain regions (e.g. cortical, hippocampal or striatal cultures), suggesting a ligand’s structure and the unique composition of proteins/lipids integrated within biological membranes across CNS locations influences mGlu_5_ NAM pharmacology^8^. Targeting receptor populations in specific brain regions also produces distinct therapeutic outcomes *in vivo*; mGlu_5_ inhibition in the medial prefrontal cortex versus basolateral amygdala have opposing effects on pain behaviours^9^. A more comprehensive understanding of mGlu_5_ NAM pharmacology in different brain regions could better predict drug effects *in vivo*, and therefore guide rational drug discovery.

Sex differences are another critical factor limiting translation of novel therapeutics. The efficacy of mGlu_5_ NAMs differs between biological sex across multiple rodent neurodegeneration models^10–12^. Within the context of Alzheimer’s disease, a pathological signalling complex forms between β-amyloid, mGlu_5_ and cellular prion protein (Aβ-mGlu_5_-PrP^c^) in brain cultures from male, but not female mice, driving male-specific efficacy of mGlu_5_ inhibition^10^. The Aβ-mGlu_5_-PrP^c^ complex requires the scaffolding protein, TRIM9, in male, but not female APP/PS1 mice, indicating differential protein-protein interactions contribute to sex differences^13^. Synthetic Aβ selectively blocks G protein-gated inwardly rectifying K^+^ (GIRK) channel activity in hippocampal cultures from males only, correlating with cognitive impairment *in vivo*^14^. Membrane associated oestrogen receptor α (ERα) conferred resilience to Aβ-induced GIRK deficits in female hippocampal cultures, and oestrogen receptor activation evokes mGlu_5_-dependent CREB phosphorylation in female, but not male rat striatal cultures^15^, highlighting relevant interactions between sex hormone receptors and mGlu_5_^16^. Additionally, mGlu_5_ may differentially influence biological outcomes in a location- and sex-dependent manner, with opposing effects of increased mGlu_5_ expression in the basolateral amygdala and nucleus accumbens of stressed male and female mice^17,18^. While these studies offer valuable insights into disease mechanisms in men versus women, whether sex impacts the activation or modulation of mGlu_5_ remains unexplored. A deeper understanding of pharmacological sex differences during drug discovery could potentially identify drug candidates with better therapeutic profiles in men and women.

Studies rationalising mGlu_5_ sex differences *in vivo* with mechanistic *in vitro* data remain limited. Existing work in sex-differentiated cultures has used neonatal pups^19^ or genotyped individual embryos^10^, resulting in limited throughput. By implementing a visual workflow to quickly and accurately identify sex of late-term gestational mice, we developed sex-differentiated brain cultures amenable to medium throughput pharmacological screening, without the need for laborious genotyping. The pharmacology of structurally distinct mGlu_5_ NAMs were evaluated in male and female cortical and hippocampal cultures, revealing ligand-dependent effects of sex and brain region. Oestrogen receptor activation equally affected mGlu_5_ function between sex and brain region, suggesting functional cross-talk between sex hormone receptors is unlikely to contribute to sex-dependent pharmacology. Overall, this study highlights the importance of sex as a biological variable in the context of drug discovery.

## 2. Methodology

### 2.1 Materials

Neurobasal Medium, B27 Supplement, L-glutamine, amphotericin B, penicillin-streptomycin, foetal bovine serum (FBS), and the Phire Animal Tissue Direct PCR Kit were purchased from ThermoFisher Scientific (Melbourne, Australia). Dulbecco’s Modified Eagle’s Medium (DMEM), GelRed, quisqualate, 17β estradiol, 2-cyclohexyl-4-isopropyl-N-((5-(tetrahydro-2H-pyran-2-yl)furan-2-yl)methyl)aniline (CITFA), 2-chloro-4-[2-[2,5-dimethyl-1-[4-(trifluoromethoxy)phenyl]-1H-imidazol-4-yl]ethynyl]pyridine (CTEP) and 6-(2,2-dimethylpropyl)-2-(pyridin-2-ylmethoxy)-6,7-dihydropyrimido[2,1-c][1,4]oxazin-4(9H)-one (PF06462894) were purchased from Merck (Melbourne, Australia). Ionomycin was purchased from Sapphire Bioscience (Sydney, Australia). 3,4-dihydro-2H-pyrano[2,3-b]quinolin-7-yl)-(cis-4-methoxycyclohexyl)-methanone (JNJ16259685), N-(3-chlorophenyl)-3-[(2e)-1-methyl-4-oxoimidazo-lidin-2-ylidene]urea (fenobam) and 2-methyl-6-(phenylethynyl)pyridine (MPEP) were purchased from HelloBio (Bristol, United Kingdom). Fluo-8 acetoxymethyl ester (Fluo8), 6-nitro-7-sulfamoylbenzo[f]quinoxaline-2,3-dione (NBQX) and (S)-3,5-dihydroxyphenylglycine (DHPG) were purchased from Abcam (Melbourne, Australia). 3-chloro-5-[6-(5-fluoropyridin-2-yl)pyrimidin-4-yl]benzonitrile (TMP301), 2-chloro-4-[2-[1-(4-fluorophenyl)-2,5-dimethyl-1H-imidazol-4-yl]ethynyl]pyridine (basimglurant), 6-fluoro-2-[4-(2-pyridyl)-3-butyn-1-yl]imidazo[1,2-a]pyridine (dipraglurant), N-(5-fluoropyridin-2-yl)-6-methyl-4-(pyrimidin-5-yloxy)pyridine-2-carboxamide (auglurant) and (-)-(3aR,4S,7aR)-4-hydroxy-4-[2-(3-methylphenyl)ethynyl]perhydroindole-1-carboxylic acid methyl ester (mavoglurant) were purchased from Focus Bioscience (Brisbane, Australia).. *Rbm31* primers were purchased from Bioneer Corporation (Daejeon, South Korea). 3-fluoro-N-(4-methylthiazol-2-yl)-5-(pyrimidin-5-yloxy)benzamide (VU0409106) and N-(3-chloro-2-fluorophenyl)-3-cyano-5-fluoro-benzamide (VU0366248) were generously gifted from Prof Jeff Conn (Vanderbilt University). Unless otherwise specified, other reagents were purchased from Merck and were of analytical grade. Full material details including product codes are provided in Supplementary Table 1.

### 2.2 Animals and husbandry

Animal experiments were approved by the Monash Institute of Pharmaceutical Sciences Animal Ethics Committee (Project ID: 37022). Pregnant female Asmu:Swiss wild-type mice 8-12 weeks of age were provided by the Monash Animal Research Platform (Melbourne, Australia), and housed overnight with food and water *ad libitum*. Mice were housed under a 12 h light/dark cycle (07:00-19:00) in an environmentally controlled laboratory (ambient temperature 22-24°C, ambient humidity 45-65%).

### 2.3 Primary cell culture

Pregnant females were humanely killed by cervical dislocation at gestational day (GD) 16-16.5. Cultures were performed as previously reported^6^. In brief, pregnancies were timed to ensure consistent embryo development, with GD0 considered the day the vaginal plug was found. Immediately after cervical dislocation, embryos were dissected from the uterine horns and killed by decapitation. The head and corresponding body of each embryo was transferred to an individual well of a transparent 12-well plate (Corning) containing cold Hank’s Balanced Salt Solution (5.3 mM KCl, 0.44 mM KH_2_PO4, 0.34 mM Na_2_HPO_4_.7H_2_O, 138 mM NaCl, 5.6 mM D-glucose, pH = 7.4). Biological sex was assigned as either male or female (as per section 2.4), and embryos pooled by sex assignment. Brains were gently removed from the skull, and the cortices and hippocampi isolated under a dissecting microscope. Cortical and hippocampal tissue was gently dissociated into a minimal volume of Hank’s Balanced Salt Solution, then resuspended in Neurobasal medium supplemented with B-27 Supplement, penicillin-streptomycin (100 U/mL), amphotericin B (1.25 μg/mL) and L-glutamine (2 mM). Cultures were plated onto cell culture plates coated with poly-D-lysine (50 µg/mL, 15 min, 37°C) and foetal bovine serum (>1 h, ambient temperature) at approximately 100,000 cells/well, then maintained at 37°C and 5% CO_2_ for 6-8 days prior to experimentation. Primary cultures comprised a mixed population of neurons and glia.

### 2.4 Sex determination

Sex was assigned to late-term gestational mice as previously described^23^. Briefly, embryonic genitalia were examined to distinguish male versus female characteristics, which differentiate between GD15 and GD17^23^. During an initial training phase, tails were removed and stored at -20°C for post-hoc confirmation of genetic sex. DNA was extracted from tail samples using the Phire Animal Tissue Direct PCR Kit as per the manufacturer’s instructions, then amplified using primers flanking an 84-base pair deletion of the X-linked *Rbm31* gene relative to its Y-linked gametolog, as described previously^24^. Polymerase chain reaction was performed on a thermal cycler using the following conditions: initial denaturation: 2 min at 94°C, denaturation: 20 s at 94°C, annealing: 20 s at 60°C, extension: 30 s at 72°C (30 cycles), final extension: 5 min at 72°C. The polymerase chain reaction product was separated by gel electrophoresis on a 1.5% w/v agarose gel in Tris-borate-EDTA buffer (130 mM Tris base, 45 mM boric acid, 2.5 mM EDTA) with 0.001% v/v GelRed (60 V, 3 h), then visualised using ultraviolet imaging (GelDoc EZ Imager, BioRad). Sex assignment was considered correct if the assigned sex matched the PCR confirmed genotype (male: XY, double band; female: XX, single band).

### 2.5 Ca^2+^ mobilisation assay

Single-sex cortical and hippocampal cultures were plated onto clear-bottom, black or clear-walled 96-well plates for Ca^2+^ mobilisation assays. At days *in vitro* (DIV) 6-8, brain cultures were serum starved for 6 h in high glucose, glutamine free Dulbecco’s Modified Eagle’s Medium supplemented with 20 mM HEPES. Brain cultures were loaded with the Ca^2+^ sensitive indicator dye, Fluo-8AM (0.8 µM) in assay buffer (5.3 mM KCl, 0.44 mM KH_2_PO_4_, 0.34 mM Na_2_HPO_4_.7H_2_O, 138 mM NaCl, 5.6 mM D-glucose, 0.49 mM MgCl_2_.6H_2_O, 0.41 mM MgSO_4_.7H_2_O, 1.2 mM CaCl_2_, 20 mM HEPES, 4 mM probenecid, pH = 7.4) for 45-60 min. Cultures were treated for 30 min with variable concentrations of mGlu_5_ allosteric modulators, oestrogen receptor agonists (10 μM) or vehicle (0.3% DMSO). Brain cultures were concomitantly treated for 30 min with 100 nM NBQX (AMPA receptor inhibitor) and 1 μM JNJ16259685 (mGlu_1_ inhibitor) to block off-target effects of agonist stimulation, prior to stimulation with the mGlu_5_ surrogate agonists, quisqualate or DHPG. Changes in fluorescence intensity (excitation: 480 nm, emission: 530 nm) were detected using an FDSS/μCELL plate imager (Hamamatsu Photonics) or a Flexstation III (Molecular Devices) as a measure of Ca^2+^ mobilisation. A 20 s baseline was recorded prior to agonist stimulation. All experiments were conducted at 37°C, using pre-warmed reagents, under low light conditions. Raw fluorescence values were baseline corrected prior to plotting concentration response curves. For NAM modulation studies, concentration response curves were constructed using peak height. For studies exploring the effect of oestrogen receptor activation on mGlu_5_ agonism, concentration response curves were constructed using peak area.

### 2.6 Data analysis

All data analysis was performed using GraphPad Prism software (version 10). For studies examining mGlu_5_ activation alone, concentration response curves were normalised to the maximum response evoked by 1 µM ionomycin to compare agonist activity, or the impact of oestrogen receptor activation, across each culture condition. Potency (pEC_50_) and maximal effect (E_max_) were estimated from individual experiments using a three-parameter Hill equation, as per equation 1:

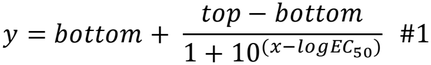

where EC_50_ describes agonist potency, defined as the molar concentration required to produce a half maximal response, and “top” and “bottom” describe the maximum and minimum plateaus, respectively.

For NAM modulation of quisqualate, concentration response curves were normalised to the maximal agonist response, determined by a three-parameter Hill equation. Affinity (pK_B_) and cooperativity (logβ) were estimated from global curve fits using the operational model of allosteric modulation of agonism, defined by equation 2:

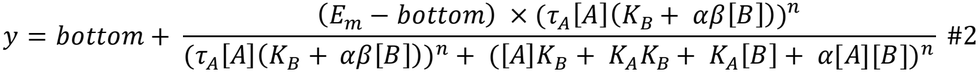

where α describes the reciprocal affinity cooperativity between orthosteric and allosteric ligands, and β describes an efficacy scaling factor for the effect of allosteric ligand on orthosteric agaonist. As mGlu_5_ NAMs have a negligible effect on orthosteric ligand affinity^25^, α was constrained to a neutral value of 1. [A] and [B] represent the molar concentration of orthosteric and allosteric ligand respectively, with the former being constrained to the submaximal (∼EC_80_) concentration added in the presence of allosteric ligand. K_A_ and K_B_ are the equilibrium dissociation constant of the orthosteric and allosteric ligand respectively. K_A_ was constrained to a previously reported value (quisqualate: 28.8 nM^26^). τ_A_ and τ_B_ describe the intrinsic efficacy of orthosteric and allosteric ligands, respectively. τ_B_ was constrained to a value approaching 0 as the studied allosteric ligands did not demonstrate intrinsic agonist efficacy. E_m_ and n describe the maximal system response and the transducer slope, respectively.

Pharmacological parameters for each ligand were compared across each culture condition using a one-way ANOVA and Šidák’s post-hoc multiple comparisons test. For studies evaluating the impact of oestrogen receptor activation on mGlu_5_ function, parameters were compared using two-way ANOVA (main effects of treatment and cell type). Statistical significance was determined by *p*<0.05.

## 3. Results

### 3.1 Validation of sex differentiated primary mouse brain cultures

Biological sex is defined as a construct related to genetic, anatomical and physiological attributes, typically simplified to a male-female dichotomy^27^. However, individual characteristics exist on a natural spectrum and may not always align within a discrete binary, leading to diverse intersex variants^28^. In this study, sex was broadly considered with two key criteria – phenotypic sex: determined by the anatomy of external genitalia, analogous to sex assigned at birth in humans, and genetic sex: defined by the complement of sex chromosomes (XX or XY). To evaluate sex differences in receptor function and pharmacology, it was imperative to first validate the accuracy of assigning sex to late-term gestational mice based on the developing anatomy, as previously described^23^. At ∼GD16.5, male and female anatomy is sufficiently differentiated for robust and accurate sex assignment (Figure 1A). After an initial training session based on published photographs^23^, phenotypic sex during the first culture session was assigned in accordance to genetic sex with 93% accuracy, confirmed using PCR (Figure 1B). Male embryos presented with two distinct bands, due to the presence of both the X and Y chromosomal versions of the *Rbm31* gene. With additional experience, the accuracy rate increased to 100% and was sustained for three subsequent independent cultures (Figure 1C). These data validate the brain cultures as “single-sex” without the need for laborious genotyping, and provide a medium throughput platform to explore sex-dependent pharmacology *in vitro*.

**Figure 1:**
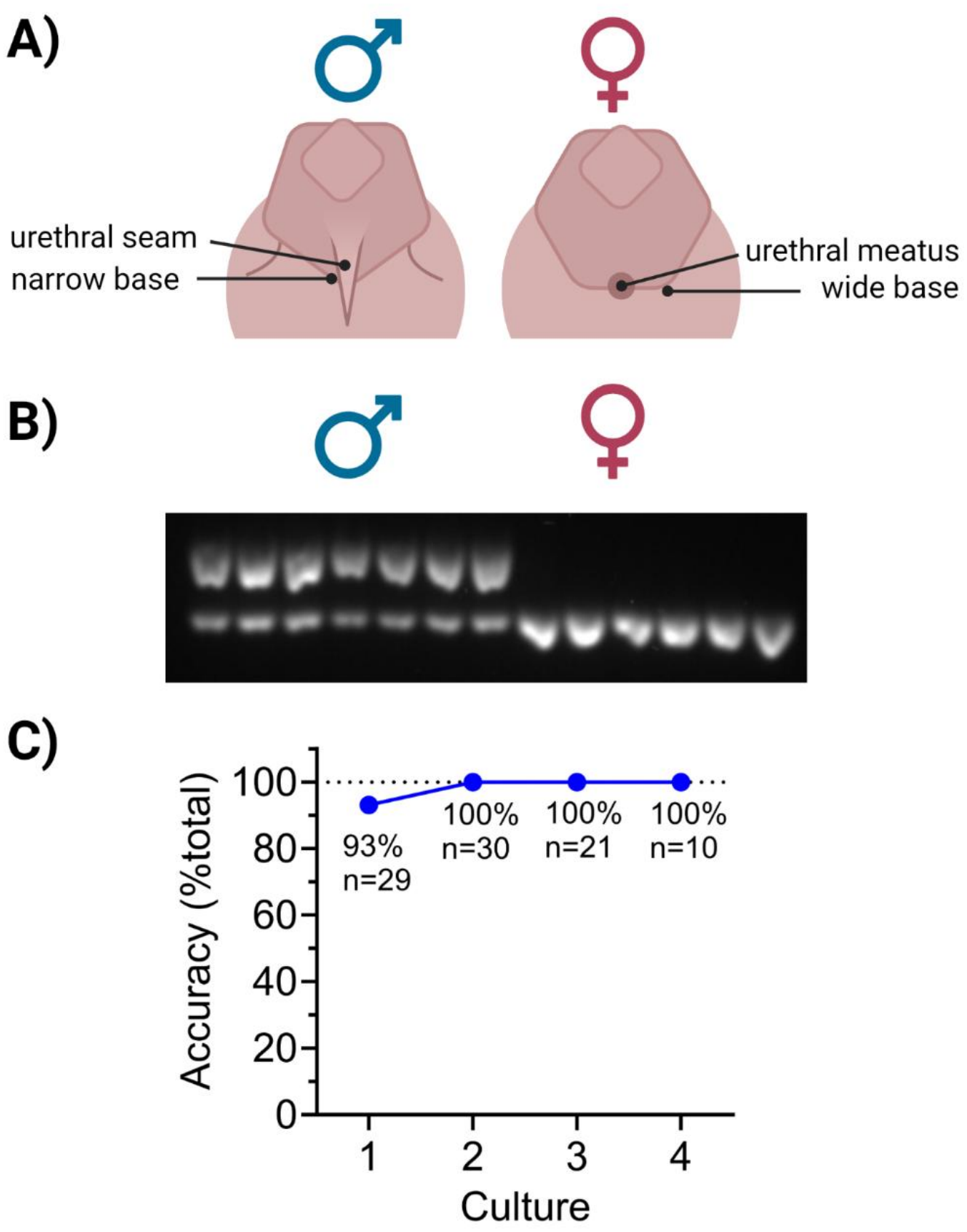
Genotype confirmation of sex assignment using polymerase chain reaction amplification of X and Y linked *Rbm31* gene. **(A)** Anatomical differences in the developing genitalia of gestational day ∼16.5 mice. Diagram illustrates a near ventral view of the external genitalia. Males were identified by the presence of a urethral seam at the base of the genital tubercle along the ventral midline. The overall shape of the male prepuce resembles an irregular pentagon due to the narrow, raised base at the urethral seam. Females were identified by a wider based hexagonal tubercle and the presence of a proximal urethral meatus. **(B)** Representative images demonstrating gel electrophoresis separation of PCR products. Male samples genetically contain XY chromosomes, leading to a PCR product containing the full-length Y-linked gametolog and the X-linked gametolog with an 84 base pair deletion. Female samples, genetically XX, only contain the shorter X-linked fragment. **(C)** Accuracy of sex assignment from n=4 independent cultures. Data represent the proportion of correct sex assignments, in which genotype confirmed sex aligned with the phenotypic sex assignment, from indicated number of embryos. Figure created using Biorender.com.

### 3.2 mGlu_5_ allosteric ligands display sex- and brain region-dependent pharmacological profiles in sex-differentiated cortical and hippocampal cultures

Sex differences in mGlu_5_ activation and modulation were next evaluated in sex-differentiated cortical and hippocampal cultures. A panel of twelve mGlu_5_ NAMs were included in this study. MPEP and M-5MPEP are disubstituted alkynes representing prototypical NAMs with strong and weak negative cooperativity, respectively^29,30^. We tested NAMs from chemical scaffolds distinct from MPEP, including VU0409106 (aryl ether series)^21^, VU0366248 (3-cyano-5-fluoro-*N*-arylbenzamide series)^22^, auglurant (picolinamide series)^31^ and PF04642894 (morpholinopyrimidone series)^32^. Auglurant and PF06462894 were intended for clinical progression but terminated due to metabolism-related adverse effects and toxicity in non-human primates^32–36^. Finally, we included fenobam, basimglurant, dipraglurant, mavoglurant and TMP301 to represent mGlu_5_ NAMs that have progressed into clinical trials^38–47^. Similarly, we also tested CTEP, a basimglurant analogue with optimised pharmacokinetics for long term rodent studies, for which prior reports illustrate pronounced sex differences^10–12,48^.

Quisqualate evoked a robust mGlu_5_-dependent Ca^2+^ response (Figure 2A). The maximal quisqualate response and potency were comparable between culture types (Figure 2B-C). Next, modulation of quisqualate-mediated Ca^2+^ mobilisation was evaluated in male and female cortical cultures, using a full panel of twelve structurally distinct allosteric ligands (Figure 3). The tested ligands modulated quisqualate-mediated Ca^2+^ mobilisation to varying degrees. VU0366248 did not appreciably modulate quisqualate-mediated Ca^2+^ mobilisation, indicating neutral cooperativity. For all other ligands, two key pharmacological parameters were derived from the quisqualate inhibition curves: affinity (pK_B_), which describes the strength of mGlu_5_ binding; and cooperativity (logβ) for the direction and magnitude of modulator effects on agonist efficacy. Select ligands partially attenuated quisqualate-mediated Ca^2+^ mobilisation, with the magnitude of negative cooperativity as follows: PF06462894 ≥ CTEP ≥ TMP301 ≥ mavoglurant ≥ VU0409106 ≥ auglurant > M-5MPEP. MPEP, basimglurant, fenobam and dipraglurant fully abolished the agonist response, indicating strong negative cooperativity. Cooperativity estimates were consistent in males versus females for all ligands. Similarly, all tested ligands showed comparable affinity between male and female cultures, excluding auglurant, which had 4.1-fold lower affinity in female cortical cultures (Table 2).

**Figure 2:**
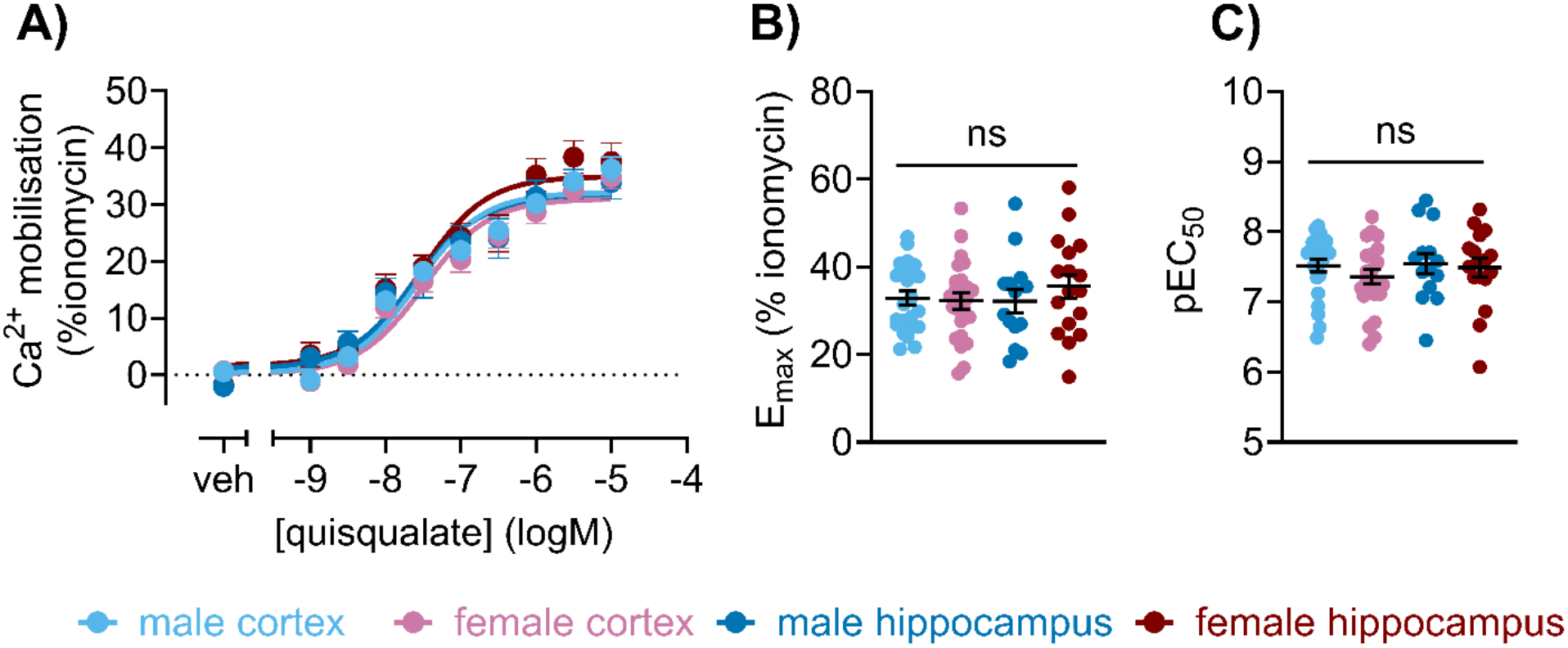
Comparison of quisqualate-mediated Ca^2+^ mobilisation in male and female cortical and hippocampal cultures. **(A)** Quisqualate-mediated Ca^2+^ mobilisation, normalised to the responses evoked by vehicle (0.3 % DMSO) and ionomycin (1 µM). Data from individual experiments were fitted with a three-parameter Hill equation to estimate the maximal effect **(B)** and potency **(C)**. Data represent mean ± SEM from n=14-23 independent experiments performed in duplicate. Statistical analysis was performed using one-way ANOVA, α = 0.05.

**Figure 3:**
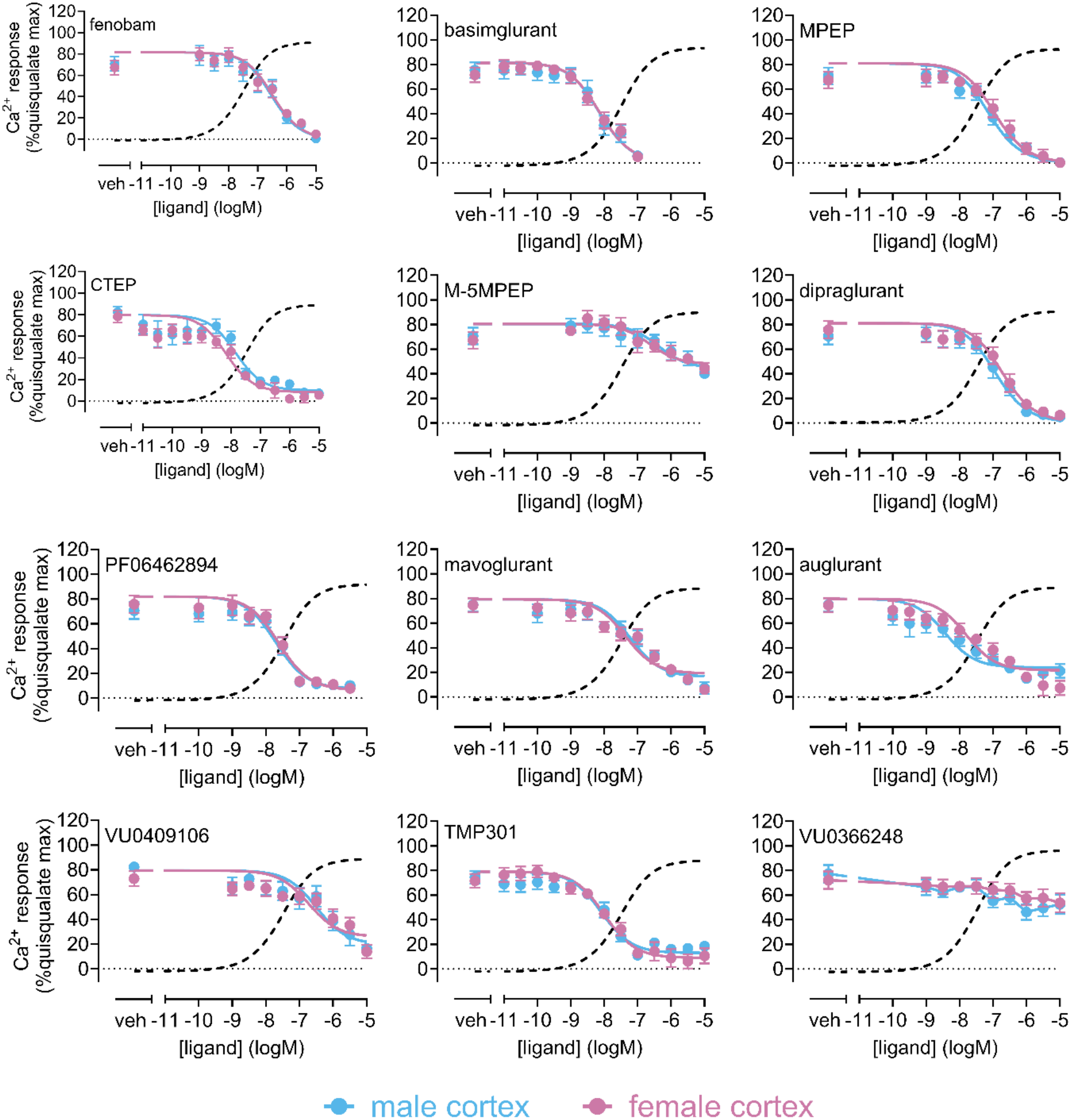
Modulation of quisqualate-mediated Ca^2+^ mobilisation in male and female cortical cultures. Cultures were pretreated for 30 min with the indicated concentration of allosteric ligand, then stimulated with ∼EC_80_ quisqualate (300 nM). Data represent mean ± SEM from n=7-14 independent experiments, performed in duplicate. Data were normalised to the maximum plateau of the agonist response determined by a three-parameter Hill equation, then fitted to the operational model of allosteric modulation of agonism. For ligands displaying neutral cooperativity (VU0366248), no curve fits are presented. Black dotted lines describe a shared quisqualate curve, previously presented in Figure 2.

**Table 2:** Affinity and cooperativity estimates for mGlu_5_ allosteric ligand modulation of quisqualate-mediated Ca^2+^ mobilisation in cortical cultures. Parameters are estimated based on global curve fitting using the operational model of allosteric modulation of agonism, from the indicated number of experiments (n).

|  | **male cortical cultures** |  |  | **female cortical cultures** |  |  |
|  | **pK<sub>B</sub><sup>a</sup>** | **logβ<sup>b</sup>** | **n<sup>c</sup>** | **pK<sub>B</sub>** | **logβ** | **n** |
|---|---|---|---|---|---|---|
| TMP301 | 8.20 ± 0.12 | -0.98 ± 0.18 | 14 | 8.11 ± 0.12 | -1.16 ± 0.27 | 13 |
| basimglurant | 8.29 ± 0.10 | full NAM<sup>d</sup> | 11 | 8.29 ± 0.10 | full NAM | 12 |
| CTEP | 7.95 ± 0.13 | -1.11 ± 0.25 | 9 | 8.29 ± 0.13 | -1.19 ± 0.28 | 10 |
| fenobam | 6.69 ± 0.11 | full NAM | 9 | 6.64 ± 0.11 | full NAM | 9 |
| MPEP | 7.29 ± 0.10 | full NAM | 9 | 7.12 ± 0.10 | full NAM | 9 |
| M-5MPEP | 6.42 ± 0.31 | -0.33 ± 0.08 | 9 | 6.67 ± 0.32 | -0.29 ± 0.07 | 9 |
| dipraglurant | 7.07 ± 0.10 | full NAM | 9 | 6.86 ± 0.10 | full NAM | 10 |
| mavoglurant | 7.32 ± 0.14 | -0.87 ± 0.14 | 13 | 7.45 ± 0.14 | -0.79 ± 0.12 | 13 |
| auglurant | 8.51 ± 0.15 | -0.67 ± 0.08 | 13 | 7.90 ± 0.15<sup>e</sup> | -0.72 ± 0.10 | 13 |
| PF06462894 | 7.82 ± 0.12 | -1.23 ± 0.27 | 9 | 7.73 ± 0.12 | -1.29 ± 0.30 | 10 |
| VU0409106 | 6.59 ± 0.19 | -0.76 ± 0.17 | 8 | 6.81 ± 0.18 | -0.62 ± 0.11 | 10 |

<sup>a</sup>pK<sub>B-</sub> denotes the negative logarithm of the equilibrium dissociation constant.
<sup>b</sup>logβ denotes the logarithm of the efficacy cooperativity scaling factor with quisqualate.
<sup>c</sup>n denotes the number of independent experiments, performed in duplicate.
<sup>d</sup>full NAM denotes complete inhibition of quisqualate-mediated Ca<sup>2+</sup> mobilisation, where β approaches 0.
<sup>e</sup>Significantly different between sex (female vs male), one-way ANOVA, Šídák's multiple comparisons test, *p*<0.05.

Next, we tested a subset of six prototypical and clinically relevant mGlu_5_ NAMs in sex-differentiated hippocampal cultures (Figure 4). All six ligands partially attenuated quisqualate-mediated Ca^2+^ mobilisation. Cooperativity estimates were comparable between males and females for all tested ligands. Affinity estimates were comparable between sexes, excluding basimglurant, which had 3-fold higher affinity in male versus female hippocampal cultures (Table 3). Comparing pharmacological parameters between cultures from distinct brain regions revealed further differences in mGlu_5_ NAM pharmacology (Figure 5). Select ligands (basimglurant, fenobam and MPEP) showed weaker negative cooperativity in hippocampal versus cortical cultures, whereas others (TMP301, CTEP and M-5MPEP) were comparable between brain regions. Affinity estimates were generally higher in male hippocampal versus cortical cultures (M-5MPEP: 19-fold, fenobam: 15-fold, CTEP: 10-fold, basimglurant: 8-fold, TMP301: 4-fold), although MPEP affinity was comparable across all culture types. Fenobam alone had greater affinity (6-fold) in female hippocampal versus cortical cultures. Taken together, these data suggest mGlu_5_ activation is consistent between sex and brain region, whereas mGlu_5_ modulation by structurally distinct NAMs differs across cellular contexts in a ligand-dependent manner.

**Figure 4:**
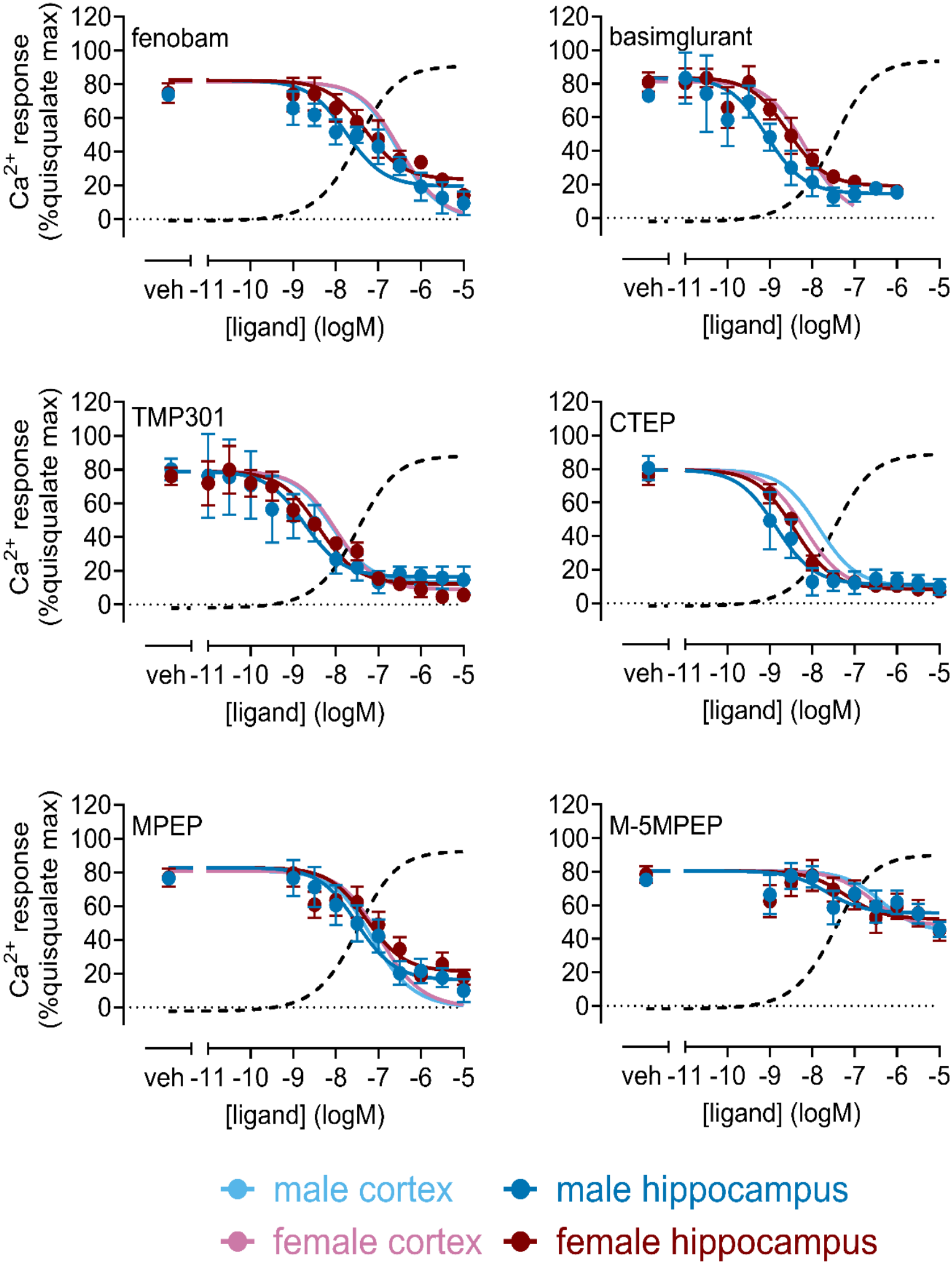
Modulation of quisqualate-mediated Ca^2+^ mobilisation in male and female hippocampal cultures. Cultures were pretreated for 30 min with the indicated concentration of allosteric ligand, then stimulated with ∼EC_80_ quisqualate (300 nM). Data represent mean ± SEM from n=7-10 independent experiments, performed in duplicate. Data were normalised to the maximum plateau of the agonist response determined by a three-parameter Hill equation, then fitted to the operational model of allosteric modulation of agonism. Black dotted lines describe a shared quisqualate curve, previously presented in Figure 2. The mean curve fits for each ligand in male and female cortical cultures (Figure 3) are replotted in parallel for ease of comparison.

**Figure 5:**
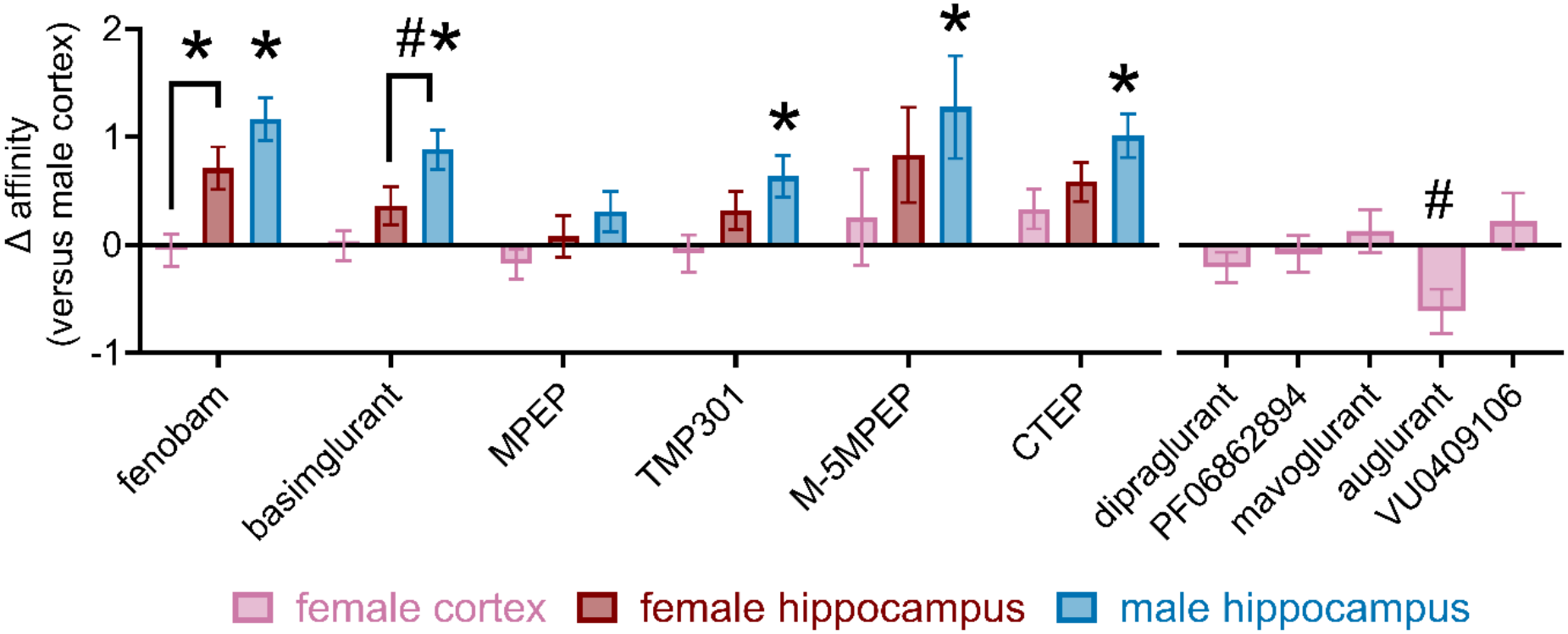
Comparison of mGlu_5_ NAM affinity estimates in male and female cortical and hippocampal cultures. Affinity estimates determined from modulation of quisqualate-mediated Ca^2+^ mobilisation (presented in Table 2 and Table 3) were expressed as the mean difference ± SEM relative to the pK_B_ estimate in male cortical cultures, to showcase differences between sex and brain region. Values greater than zero indicate higher affinity relative to male cortical cultures. Statistical analysis performed using one-way ANOVA, Šidák’s multiple comparisons test, α = 0.05. Asterisk (*) denotes significant different between brain region (hippocampus vs cortex). Octothorpe (#) denotes significant difference between sex (male vs female).

**Table 3:** Affinity and cooperativity estimates for mGlu_5_ allosteric ligand modulation of quisqualate-mediated Ca^2+^ mobilisation in hippocampal cultures. Parameters are estimated based on global curve fitting using the operational model of allosteric modulation of agonism, from the indicated number of experiments (n) ± SEM.

|  | **male hippocampal cultures** |  |  | **female hippocampal cultures** |  |  |
|  | **pK<sub>B</sub><sup>a</sup>** | **logβ<sup>b</sup>** | **n<sup>c</sup>** | **pK<sub>B</sub>** | **logβ** | **n** |
|---|---|---|---|---|---|---|
| TMP301 | 8.83 ± 0.15<sup>d</sup> | -0.86 ± 0.13 | 8 | 8.52 ± 0.13 | -1.01 ± 0.17 | 10 |
| basimglurant | 9.18 ± 0.15<sup>d</sup> | -0.93 ± 0.16 | 8 | 8.66 ± 0.15<sup>e</sup> | -0.80 ± 0.19 | 10 |
| CTEP | 8.96 ± 0.15<sup>d</sup> | -1.05 ± 0.17 | 7 | 8.54 ± 0.12 | -1.12 ± 0.22 | 9 |
| fenobam | 7.86 ± 0.17<sup>d</sup> | -0.79 ± 0.12 | 8 | 7.40 ± 0.17<sup>d</sup> | -0.69 ± 0.10 | 10 |
| MPEP | 7.61 ± 0.16 | -0.88 ± 0.15 | 8 | 7.37 ± 0.17 | -0.74 ± 0.12 | 9 |
| M-5MPEP | 7.70 ± 0.36<sup>d</sup> | -0.21 ± 0.04 | 9 | 7.25 ± 0.31 | -0.25 ± 0.05 | 10 |

<sup>a</sup>pK<sub>B-</sub> denotes the negative logarithm of the equilibrium dissociation constant.
<sup>b</sup>logβ denotes the logarithm of the efficacy cooperativity factor with quisqualate.
<sup>c</sup>n denotes the number of independent experiments, performed in duplicate.
<sup>d</sup>Significantly different between brain regions (hippocampus vs cortex), one-way ANOVA, Šídák's multiple comparisons test, *p*<0.05.
<sup>e</sup>Significantly different between sex (female vs male), one-way ANOVA, Šídák's multiple comparisons test, *p*<0.05.

### 3.3 G protein-coupled oestrogen receptor (GPER) but not pan-oestrogen receptor activation influences mGlu_5_ activity

We reasoned functional cross-talk between oestrogen receptors and mGlu_5_ could contribute to sexually dimorphic mGlu_5_ pharmacology. We explored the ability for oestrogen receptor signalling to modulate mGlu_5_ activity using cell permeable and impermeable mGlu_5_ agonists (quisqualate and DHPG respectively) to specifically probe distinct receptor pools (Figure 6). Pre-treatment with the pan-oestrogen receptor agonist, 17β oestradiol, did not affect the maximal effect or potency of quisqualate in Ca^2+^ mobilisation assays (Figure 7). In contrast, the GPER-selective agonist, CITFA, reduced quisqualate E_max_, ranging from 1.3-fold (male hippocampal cultures) to 1.6-fold (female hippocampal cultures). Two-way ANOVA indicated a significant main effect of CITFA treatment relative to vehicle, although the effect of culture type and interaction were not statistically significant, suggesting the CITFA-mediated reduction in quisqualate E_max_ was consistent across all culture conditions. CITFA pretreatment did not influence quisqualate potency. Neither 17β oestradiol nor CITFA pretreatment affected DHPG E_max_ or potency. Overall, these data indicate activation of specific oestrogen receptors could influence mGlu_5_ activity, although any functional crosstalk is consistent across male and female cortical and hippocampal cultures.

**Figure 6:**
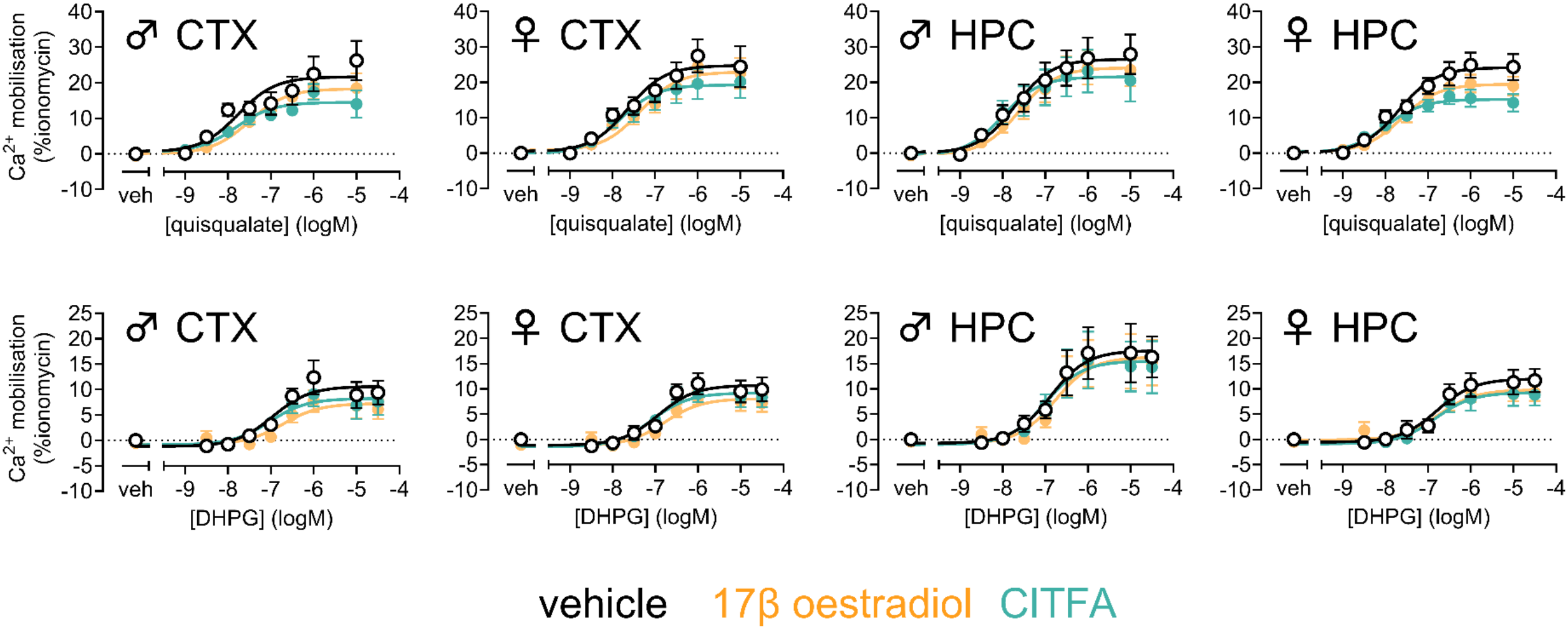
mGlu_5_-mediated Ca^2+^ mobilisation in male and female cortical and hippocampal cultures following 30 min pretreatment with oestrogen receptor agonists. Cultures were pretreated with the pan-oestrogen receptor agonist, 17β oestradiol (10 µM), or the GPER selective agonist, CITFA (10 µM), or vehicle (0.3% DMSO) for 30 min prior to stimulation with mGlu_5_ agonists, quisqualate or DHPG. Data represent mean ± SEM from n=6-10 independent experiments performed in duplicate. Data were normalised to the responses evoked by vehicle (0.3% DMSO) and ionomycin (1 µM), and fitted to three parameter Hill equations. CTX: cortical cultures, HPC: hippocampal cultures.

**Figure 7:**
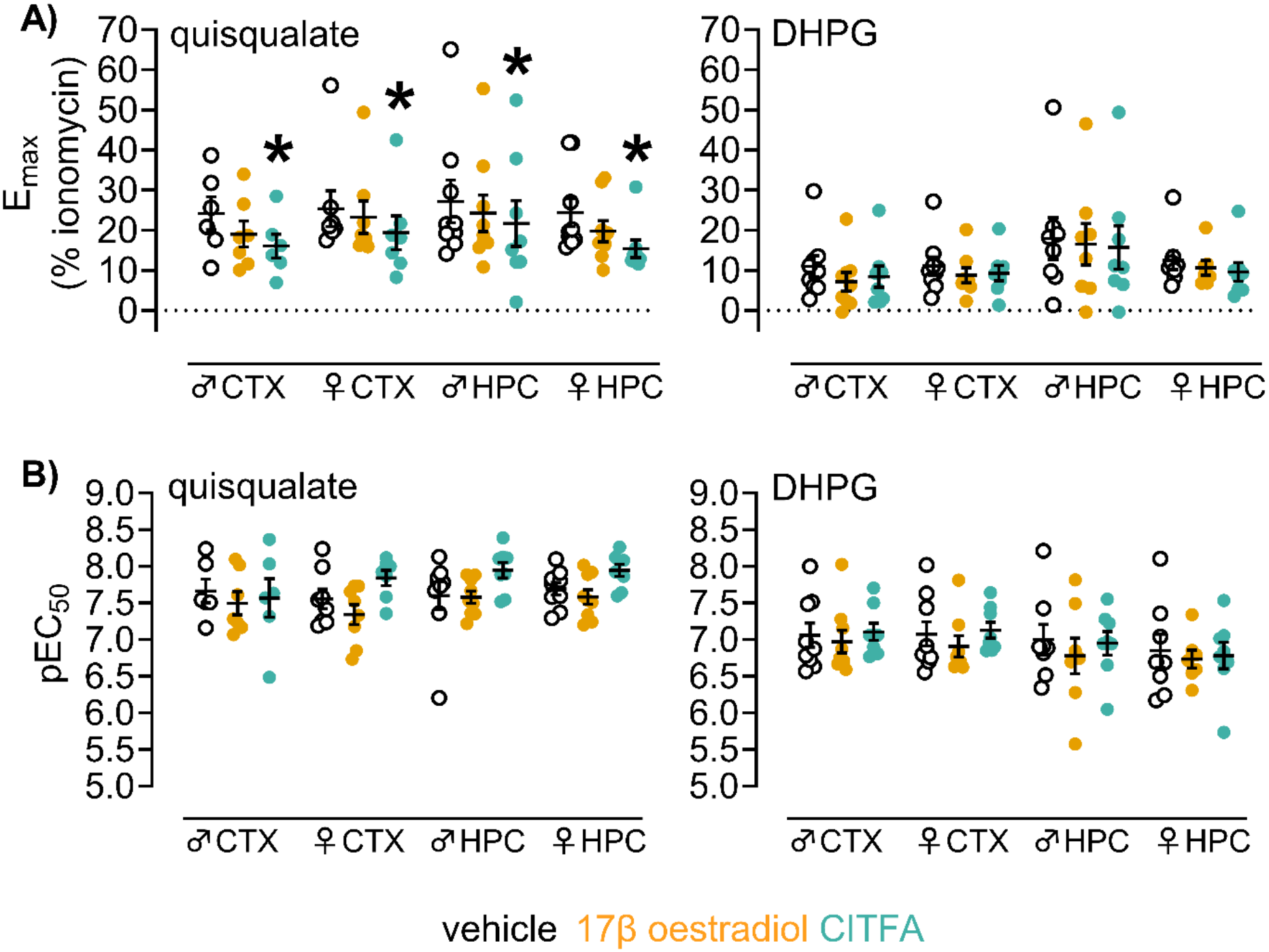
Comparison of mGlu_5_ agonist potency and maximal effect following oestrogen receptor activation. Concentration response curves previously presented in Figure 6 were used to estimate the maximal effect **(A)** and potency **(B)** of mGlu_5_ agonists, following 30 min pretreatment with vehicle (0.3% DMSO), 17β oestradiol (10 µM) or CITFA (10 µM). Data represent mean ± SEM from n=6-10 independent experiments, performed in duplicate. Data were analysed using two-way ANOVA to evaluate main effects of treatment and culture type, α = 0.05. Asterisks (*) denote a significant main effect of CITFA relative to vehicle. CTX: cortical cultures, HPC: hippocampal cultures.

## 4. Discussion

Although promising novel therapeutics for the treatment of neuropsychiatric and mood disorders, mGlu_5_ NAMs have failed to translate into effective medicines due to on- and off-target adverse effects, and poor efficacy in humans. Sex is an important biological variable affecting diverse physiological processes and drug effects^49^. Although sex differences in the therapeutic potential of mGlu_5_ NAMs are evident *in vivo*, there remains limited *in vitro* data exploring the underlying mechanisms, representing a critical translational limitation. To investigate sex differences in the pharmacology of mGlu_5_ NAMs, this study utilised sex-differentiated primary brain cultures from mouse embryos. By accurately and rapidly assigning sex to late term gestational mice during the dissection process, sex-differentiated cultures could be upscaled and were amenable to medium throughput pharmacological screening, without the need for single-brain cultures or laborious genotyping. Strikingly, mGlu_5_ NAMs displayed distinct pharmacological properties across male and female cortical and hippocampal cultures, in a ligand-dependent manner. Sex did not influence the effects of mGlu_5_ activation alone, or following oestrogen receptor activation, suggesting underlying differences in mGlu_5_ activity do not explain distinct mGlu_5_ modulation in male versus female cultures. Overall, this study highlights pharmacological sex differences *in vitro*, which could potentially inform sex-dependent therapeutic profiles in preclinical studies.

Studies evaluating mGlu_5_ NAM pharmacology in primary neurons have, to date, used mixed sex cultures, ignoring any potential effect of biological sex. Here, auglurant and basimglurant showed higher affinity in male versus female cortical and hippocampal cultures, respectively, revealing an effect of biological sex. Affinity estimates were generally higher in hippocampal versus cortical cultures, albeit in a sex- and ligand-dependent manner. Cooperativity estimates varied between brain region, but not sex, for select ligands (basimglurant, fenobam, MPEP) only. While basimglurant and fenobam have been tested in clinical trials that included both men and women, safety and efficacy data were not reported by sex, making it difficult to speculate whether the observed sex differences herein are connected to clinical outcomes^38,45,46^. Previous data demonstrated mGlu_5_ NAM potency differed across cultures from distinct brain regions (i.e. cortex, striatum, hippocampus)^8^. Importantly, the observed potency differences were ligand-dependent, and predicted by the lipophilic ligand efficiency, a composite parameter normalising potency against lipophilicity^50^, suggesting both the ligand’s structure and the composition of specific biological membranes impact mGlu_5_ NAM potency^8^. It is feasible underlying sex differences in membrane composition ^51^ could similarly modify the ability of select ligands to bind allosteric sites within the transmembrane domain. In contrast, orthosteric ligands bind within the extracellular venus flytrap domain, and may be unaffected by distinct membrane composition. Indeed, the data presented herein suggests sex and brain region affect mGlu_5_ modulation, but not receptor activation, possibly indicating pharmacological sex-differences are determined by changes in allosteric ligand binding. Similarly, Aβ binds to mGlu_5_ in male, but not female brain cultures, highlighting sex differences in ligand binding could relate to differences in receptor structure or membrane composition^10^. More recently, sex specific interactions between mGlu_5_ and the scaffolding protein, TRIM9, were identified as a critical regulator of the Aβ-mGlu_5_-PrP^c^ polyprotein complex, further reinforcing the biophysical and pathological consequences of sex-dependent protein-protein or protein-lipid interactions^13^. Sex differences in post-translational modifications and regulatory proteins could also feasibly contribute to sex-dependent mGlu_5_ NAM pharmacology, which could be investigated in future studies^52–54^. Collectively, this study emphasises the importance of exploring pharmacology of drug candidates across diverse cellular contexts.

Sex hormones modulate mGlu function through oestrogen receptor activation, which could feasibly contribute to sex differences *in vitro*^15,55^. In neonatal cultures from female, but not male rats, 17β oestradiol initiates ERα-dependent mGlu signalling to increase CREB phosphorylation, with functional crosstalk driven through mGlu_1_ and mGlu_5_ in hippocampal and striatal neurons respectively^15,55^. Here, pretreatment with 17β oestradiol had no effect on DHPG- or quisqualate-mediated Ca^2+^ mobilisation in male and female cortical and hippocampal cultures. Although several experimental differences make it difficult to compare between studies, including species (rat vs mouse), age (neonatal vs embryonal), functional measure (CREB vs Ca^2+^) and sensitivity (single cell vs population), the data presented suggest 17β oestradiol does not influence mGlu_5_ function in male or female murine cortical or hippocampal embryonal cultures. Interestingly, the GPER-selective agonist, CITFA, attenuated quisqualate- but not DHPG-mediated Ca^2+^ mobilisation. Quisqualate is membrane permeable, whereas DHPG selectively targets cell surface receptors^56^, suggesting the effects of GPER may be location-dependent and mediated via intracellular pools of mGlu_5._ GPER activation is necessary for a form of mGlu-dependent long term depression in the CA3 hippocampus, highlighting potential functional crosstalk between GPER and mGlu_5_^57^. However, the CITFA-mediated reduction in quisqualate E_max_ was comparable between all culture types, suggesting these effects do not contribute to distinct mGlu_5_ activity in males versus females. Overall, these findings suggest sex hormones are unlikely to explain sex differences in mGlu_5_ NAM pharmacology.

The effect of sex and brain region on mGlu_5_ NAM pharmacology could also relate to distinct neuronal morphology between culture types. Here, select mGlu_5_ NAMs had higher affinity in hippocampal versus cortical cultures, and also higher affinity in male versus female cultures. Cultured neurons from P0 mouse pups show higher dendritic complexity in male versus female hippocampal, but not cortical cultures^58^. In contrast, hippocampal and cortical neurons are both more complex in P28 brain slices from male and female adolescent mice^58^. Additionally, hippocampal neurogenesis occurs faster in male versus female rat pups^59^, and the rat hippocampus develops faster than the cortex, which matures throughout adolescence^60^. These findings highlight differences in maturation rates between sex and brain regions, which may be linked to the apparent affinity of mGlu_5_ NAMs between culture types. Furthermore, NAM pharmacological profiles may be influenced by differences in the relative expression of distinct mGlu_5_ splice variants over development, which this study did not address. In rats, mGlu_5_ is predominantly expressed as the shorter mGlu_5_a variant during development, switching to the longer mGlu_5_b variant between birth and adolescence, in a brain region-dependent manner^53,61,62^. However, it remains unknown whether the proportional expression of distinct splice variants differs between males and females, or between cortical and hippocampal cultures and if so, whether this contributes to our observed pharmacological differences. Further work is required to understand whether distinct maturation rates influence relative mGlu_5_ expression and distribution, or indeed other key interacting proteins/lipids, and whether these changes contribute to sex-specific pharmacology. Importantly, sex differences were only observed for select ligands, indicating multiple overlapping mechanisms are likely at play.

Overall, this study explored sex differences in mGlu_5_ NAM pharmacology, using sex-differentiated cortical and hippocampal cultures amenable to medium throughput functional assays. Excitingly, this approach could be implemented early within drug discovery campaigns, providing an opportunity to screen for potential sex differences during lead development. We demonstrated for the first time sex affects mGlu_5_ NAM affinity, albeit in a ligand-dependent manner. Sex differences could not be explained by oestrogen receptor interactions or differences in mGlu_5_ activation. Notably, these differences were observed in isolated brain cultures from embryos. Therefore, sex differences were evident in the absence of integrated physiology and prior to sexual maturation, strongly supporting fundamental differences in the underlying biology. Ligand-dependent differences in affinity and cooperativity were also observed in cultures from different brain regions. While this study identified potentially relevant differences in mGlu_5_ pharmacology between sex-differentiated cortical and hippocampal cultures, further work is required to evaluate if these differences translate into a disease context. It is possible altered protein-protein interactions could differentially affect mGlu_5_ NAM binding and signalling in healthy versus disease models. While further work is required to understand whether these distinct pharmacological profiles vary between healthy and disease contexts, or relate to therapeutic effects *in vivo*, optimising pharmacological profiles for specific sex and brain regions could provide an avenue for novel rationally designed precision medicines targeting mGlu_5_.

## CRediT authorship contribution

**Jackson A. Kos**: Conceptualization, Data curation, Formal analysis, Investigation, Methodology, Validation, Visualization, Writing – original draft, Writing – review and editing.

**Monica Langiu**: Conceptualization, Data curation, Formal analysis, Investigation, Methodology, Validation, Visualization, Supervision, Writing – review and editing.

**Shane D. Hellyer**: Conceptualization, Data curation, Formal analysis, Investigation, Methodology, Validation, Visualization, Supervision, Writing – review and editing.

**Karen J. Gregory**: Conceptualization, Data curation, Funding acquisition, Supervision, Writing – review and editing.

## Declaration of AI and AI-assisted technologies in the manuscript preparation process

No AI or AI assisted technologies were used in the writing process of the manuscript.

## Data availability

Data will be made available on request.

