## Supplemental Table 1 for "Biological sex and brain region influence the pharmacology of metabotropic glutamate receptor 5 negative allosteric modulators"

**Supplementary Table 1: Key resources.** Unless otherwise specified, other reagents were purchased from Merck and were of analytical grade.

| **REAGENT or RESOURCE** | **SOURCE** | **IDENTIFIER** |
| --- | --- | --- |
| Chemicals, materials, peptides | | |
| 3,4-dihydro-2H-pyrano[2,3-b]quinolin-7-yl)-(cis-4-methoxycyclohexyl)-methanone (JNJ16259685) | Hello Bio | HB0348 |
| 6-nitro-7-sulfamoylbenzo[f]quinoxaline-2,3-dione (NBQX) | Abcam | ab120046 |
| (S)-3,5-dihydroxyphenylglycine (DHPG) | Abcam | ab120007 |
| 2-cyclohexyl-4-isopropyl-N-((5-(tetrahydro-2H-pyran-2-yl)furan-2-yl)methyl)aniline (CITFA) | Merck | SML3981 |
| N-(3-chlorophenyl)-3-[(2e)-1-methyl-4-oxoimidazo-lidin-2-ylidene]urea (fenobam) | Hello Bio | HB0286 |
| 2-methyl-6-(phenylethynyl)pyridine (MPEP) | Hello Bio | HB0426 |
| 3-chloro-5-[6-(5-fluoropyridin-2-yl)pyrimidin-4-yl]benzonitrile (TMP301) | Focus Bioscience | HYW062697-5MG |
| 2-chloro-4-[2-[1-(4-fluorophenyl)-2,5-dimethyl-1H-imidazol-4-yl]ethynyl]pyridine (basimglurant) | Focus Bioscience | HY-15446-10MG |
| 2-chloro-4-[2-[2,5-dimethyl-1-[4-(trifluoromethoxy)phenyl]-1H-imidazol-4-yl]ethynyl]pyridine (CTEP) | Merck | SML2306-5MG |
| 2-[2-(3-methoxyphenyl)ethynyl]-5-methylpyridine (M-5MPEP) | Gifted from Prof Jeff Conn (Vanderbilt University), synthesised as previously described^20^ | N/A |
| 6-(2,2-dimethylpropyl)-2-(pyridin-2-ylmethoxy)-6,7-dihydropyrimido[2,1-c][1,4]oxazin-4(9H)-one (PF06462894) | Merck | PZ0231 |
| 6-fluoro-2-[4-(2-pyridyl)-3-butyn-1-yl]imidazo[1,2-a]pyridine (dipraglurant) | Focus Bioscience | HY-14859-50MG |
| N-(5-fluoropyridin-2-yl)-6-methyl-4-(pyrimidin-5-yloxy)pyridine-2-carboxamide (auglurant) | Focus Bioscience | HY-16617-50MG |
| (-)-(3aR,4S,7aR)-4-hydroxy-4-[2-(3-methylphenyl)ethynyl]perhydroindole-1-carboxylic acid methyl ester (mavoglurant) | Focus Bioscience | HY-15257-5MG |
| 3-fluoro-N-(4-methylthiazol-2-yl)-5-(pyrimidin-5-yloxy)benzamide (VU0409106) | Gifted from Prof Jeff Conn (Vanderbilt University), synthesised as previously described^21^ | N/A |
| N-(3-chloro-2-fluorophenyl)-3-cyano-5-fluoro-benzamide (VU0366248) | Gifted from Prof Jeff Conn (Vanderbilt University), synthesised as previously described^22^ | N/A |
| Dulbecco’s Modified Eagle’s Medium (DMEM) | Merck | D5648 |
| high glucose, glutamine free DMEM | Merck | D6546 |
| foetal bovine serum (FBS) | ThermoFisher Scientific | A5670701 |
| quisqualic acid (quisqualate) | Merck | Q-2128 |
| fluo-8 acetoxymethyl ester (Fluo8) | Abcam | ab142773 |
| ionomycin calcium salt | Sapphire Bioscience | 11932 |
| 17β oestradiol | Merck | 3301 |
| Neurobasal Medium | ThermoFisher Scientific | 21103049 |
| B27 Supplement | ThermoFisher Scientific | 17504044 |
| L-glutamine | ThermoFisher Scientific | A2916801 |
| Amphotericin B | ThermoFisher Scientific | 15290018 |
| Penicillin-streptomycin | ThermoFisher Scientific | 15140122 |
| **Genotyping reagents** | | |
| GelRed | Merck | SCT123 |
| Phire Animal Tissue Direct PCR Kit | ThermoFisher Scientific | F140WH |
| *Rbm31* primers, forward: CACCTTAAGAACAAGCCAATACA, reverse: GGCTTGTCCTGAAAACATTTGG | Bioneer Corporation | N/A |
| **Animals** | | |
| Asmu:Swiss mice | Monash Animal Research Platform | N/A |
| **Software and algorithms** | | |
| GraphPad Prism 10 | GraphPad Software | http://www.graphpad.com |
| **Instruments and equipment** | | |
| FDSS/μCELL plate imager | Hamamatsu Photonics | N/A |
| Flexstation plate reader | Molecular Devices | I or III |
| Thermal Cycler | Applied Biosystems | 2720 |
| GelDoc EZ Imager | BioRad | N/A |
